# Effects of metabolic and arousal state on visual responses in primary and lateral association cortices

**DOI:** 10.64898/2026.12.04.771413

**Authors:** Alvin S. Chiu, Eitan M. Frankowitz, Jenny Y. Yin, Aleah G. Gallardo, Christian R. Burgess

## Abstract

Internal physiological states shape how sensory cortical neurons encode the external environment. These states can shift rapidly, in the case of arousal, or slowly, in the case of metabolic states. Understanding how these internal states shape neuronal responses is key to understanding how the brain encodes sensory information, and is often neglected in rodent studies of sensory processing. Here, we examined the effects of hunger and refeeding on visually evoked activity in the primary visual cortex (V1) and lateral visual association cortex (LVC) in mice. Using chronic two-photon calcium imaging, we tracked visually responsive neurons across fed, food-restricted, and refed states while presenting drifting grating stimuli. Food restriction broadened orientation tuning and reduced orientation selectivity in both V1 and LVC, effects that were reversed after 24 h of refeeding but not by brief access to a food. Longitudinal imaging revealed that these population-level changes reflected altered tuning within individual neurons rather than replacement by distinct responsive neuronal populations. Metabolic state also modulated response amplitude, signal-to-noise, trial-to-trial variability, and noise correlations, indicating broad effects on visual response properties. In addition to changing visual responses, food restriction altered arousal, including pupil size and running behavior. Arousal itself is a powerful modulator of visual cortical excitability, raising the possibility that the effects of food restriction are secondary to arousal. However, reduced orientation selectivity during food restriction persisted after controlling for pupil-linked and locomotor arousal states, demonstrating that metabolic state influences sensory coding independently of arousal. Together, these findings show that chronic energy deficit dynamically and reversibly reshapes visual cortical processing in both primary and association cortices, suggesting that sensory representations are adaptively regulated by internal states to balance energy conservation with encoding of the visual environment.

## Introduction

Sensory responses are dynamically regulated by both the environmental context and the internal state of an animal. Internal states such as arousal, fear, hunger, and others, impact neural responses to sensory stimuli which in turn drives appropriate behavioral responses to the specific sensory environment. Recent work has demonstrated that metabolic state, the energy deficit resulting from food-restriction, can result in reduced visual acuity, likely as a mechanism to conserve energy [1,2]. However, food-restriction-induced hunger can also selectively enhance neuronal responses in lateral visual cortex (LVC), specifically in response to visual stimuli associated with food availability [3]. Visual responses to neutral [4,5] and salient [5–8] stimuli are also modulated by arousal state, often measured by changes in pupil size and running behavior. In humans, heightened emotional arousal modulates visual processing by altering perception of neutral visual stimuli [9]. In mice, changes in pupil size modulate response properties of visual cortex neurons. Similarly, running results in gain modulation in V1, among other changes, and running versus stationary states can result in largely non-overlapping neurons responding to the same visual stimulus [4,10–15].

How the effects of arousal interact with, or underlie, the observed effects of metabolic state is unknown. Food restriction induces changes in locomotion behavior, as animals seek food while conserving energy[16–18]. In humans, food-restricted participants had greater pupil dilation to food-related and neutral stimuli while sated participants had greater pupil dilation to only food-related stimuli, highlighting the interactive nature of these states [19–22]. More broadly, much of our understanding of visual cortical responses during learning and decision making involves food or water deprivation to motivate animal subjects to learn and perform tasks, interventions that could impact arousal state and basic processing of visual stimuli. Therefore, we investigated the impact of changing metabolic state and arousal state, alone and in combination, on several aspects of visual processing in both V1 and LVC.

We used chronic *in vivo* two-photon calcium imaging of V1 and LVC neurons across changes in metabolic state in mice of both sexes. We confirmed a reduction in orientation selectivity in neurons in V1 following food restriction. We further demonstrate a similar response in LVC, and show that several other visual response properties are modulated by energy state. By chronically imaging the same neurons in both V1 and LVC across metabolic states, we show that this effect occurs both at the population and single cell level. Arousal, as measured by pupil and locomotion tracking, was strongly modulated by energy state and impacted orientation selectivity and other visual response properties. When controlling for levels of arousal, we find that effects of metabolic state on orientation selectivity persist. Together, these data demonstrate that a state of energy deficit results in reduced visual selectivity in both V1 and LVC in an arousal state independent manner. Furthermore, these data suggest that careful tracking and control of external contexts and internal states is imperative to understanding how neurons in the sensory cortex encode environmental stimuli.

## Methods

### Mice

TetO-GcaMP6s (Hze/J, JAX: 031562) x Camk2a-Cre (1Stl/J, JAX: 018966) mice were singled housed with enrichment in a University of Michigan vivarium (12-hour light and 12-hour dark cycles; lights on at 2AM; 23°C; 40–60% humidity). All animal protocols were approved by the University of Michigan’s Institutional Animal Care and Use Committee (IACUC) and are in accordance with NIH guidelines for the use and care of laboratory animals. Both male and female mice were used in this study; n = 4 males and n = 4 females. Overall health of experimental mice were monitored daily and any mice that displayed obvious signs of distress, weakness, or compromised imaging clarity were removed from the study. Animals were at least 10 weeks of age before undergoing experimental procedures. Mice were imaged across four “metabolic” states: Fed, Food-Restricted (FR), Refed 2-hours (in supplemental data), and Refed 24-hours (Refed). Mice began in the Fed state, during which they were provided standard mouse chow and water *ad libitum.* Following imaging in the Fed state, mice were food-restricted to 85% of their free-fed adult weight. Following FR imaging, mice were returned to their homecage and returned to the vivarium for 2-hours of *ad libitum* feeding. Following Refed-2hr imaging, mice were returned to their homecage and returned to the vivarium 24 hours of *ad libitum* feeding (from FR imaging). Body weights were monitored daily.

### Surgical Procedures

Mice underwent surgical procedures between 10-17 weeks of age. All surgical procedures utilized sterile techniques previously approved by University of Michigan’s IACUC. Mice were anesthetized with 4% isoflurane with an O2 flow rate of 0.8L/min for initial induction in a gas anesthesia induction chamber with assessment of adequate plane of anesthesia using the pedal-withdrawal reflex. Mice were then transferred into a stereotaxic apparatus (KOPF Model 963) and fitted with a nose-cone for isoflurane administration during surgery. Anesthesia was titrated down to 1.5-2% isoflurane and monitored throughout surgery. Ophthalmic gel was applied directly to both eyes and a shroud was placed over both eyes to prevent debris and light damage to the retina. 0.1mg/kg dexamethasone was administered approximately 1 hour before the start of surgery to manage inflammation and pain. Mice underwent implantation of a 4-stack cranial window (3x 3-mm and 1x 5-mm cranial window) directly over the visual cortex. Surgical methods for skull fragment removal and window implantation were followed according to Goldey et al[23]. Following completion of surgery, mice received a 1mL sterile saline subcutaneous injection to replenish lost fluid and a separate 5mg/kg meloxicam subcutaneous injection. Mice were allowed 10 days of recovery before beginning any experiments with an additional 5 mg/kg meloxicam injection given on the second day of recovery.

### Two-photon calcium imaging

Two-photon calcium imaging was performed with a resonant-scanning two-photon microscope (Neurolabware; 15.63 frames/s; 756 x 512 pixels/frame) interfaced with Scanbox in MATLAB 2024a. Imaging was acquired with a 16x 0.8 NA objective (Nikon) at 1.7x zoom (∼1200 x 800 μm2) at a depth of 120-200 μm below the surface of the cranial window. The cranial window was immersed using clear ultrasound gel (Mettler Sonigel Ultrasound Couplant) and shrouded with fabric during imaging. Laser power measured below the objective was 25-50 mW using an Insight X3 laser at 940 nm (Newport Corp.). Field of view (FOV) under epiflorescence imaging, rolling average under two-photon microscopy, laser power, and photomultiplier (PMT) value were recorded for each imaging session to best align and track the same FOV across imaging sessions.

### Retinotopic mapping

Primary visual cortex (V1) and lateral visual cortex (LVC) were determined using epifluorescence imaging while 20° patches of noise in six retinotopic locations were presented to the right eye. All visual stimuli were presented on an LCD monitor positioned 20cm from the right eye. Each retinotopic location was presented approximately 20 times and imaging was acquired with a GiGe2 camera (15 Hz). Images were compared to widefield retinotopic maps [24] to determine structures within the cranial window. All animals included in the study had windows centered directly over V1 and LVC (LI/LM). Animals were excluded from the study if either V1 or LVC was occluded or outside the cranial window.

### Pupil and running activity

Mice were habituated to head-fixation on a custom 3-D printed running wheel prior to conducting experiments. Pupil and running activity were simultaneously acquired during imaging. Pupil activity was acquired using a high-resolution CCD camera (No. CR-GM00-M1280, Dalsa) equipped with a 50 mm f/1.8 C-mount lens (No. M5018-MP2, Computar) directed at the left eye (non-stimulus viewing eye). The eye was illuminated using an IR light source from the microscope through the cranial window. Pupil diameter was extracted from collected videos using DeepLabCut[25]. A training dataset was generated using non-experimental pupil recordings collected on the same experimental set-up. 100 representative frames were determined using k-means clustering in DLC and manually labeled with eight points around the pupil. The model was trained on ResNet-50-based neural networks, and refined until labeling accuracy was above 95%. Experimental pupil recordings were analyzed on the model with pupil coordinates (pixels) extracted and converted to pupil diameter (mm^2^). The mouse headbar within each video was used to convert pixels to millimeters, allowing for standardization of pupil size across labeled videos. Running activity on the wheel was collected using a custom Arduino encoder. Behavioral data (pupil and running activity) and neural recordings were aligned by downsampling the NIDAQ signals (1000 Hz) to align with imaging (15.63 frames/s)

### Visual Stimulus - Drifting gratings

In each experimental condition, mice passively viewed 150-200 trials of visual stimuli (square-wave drifting gratings: 2 Hz, 0.04 cycles/degrees at 80% contrast, presented in a circular patch) presented through MonkeyLogic2 in MatLab. Visual stimuli consisted of 8 orientations (evenly spaced at 22.5° increments) moving in perpendicular directions, covering 360° (16 total stimuli). Each trial consisted of a randomized visual stimuli presented for 2 seconds followed by a 6 second intersession interval; each stimuli was shown approximately 14 times per imaging session.

### Signal extraction and image processing

Two-photon imaging was analyzed using Suite2p v0.10.3 for signal extraction, ROI detection, and ROI classification using custom parameters from Faulkner et al.[26]. Cell registration and identification accuracy was manually validated twice. Identified neurons were then processed using custom MATLAB code to calculate a ΔF/ F from the 10th percentile of a 10 second rolling average window. All neuron responses are represented as ΔF/ F to normalize any baseline changes due to noise and non-experimental factors. Final removal of non-physiological traces was performed using DBSCAN on the standard deviation of identified neurons[26].

### Alignment of imaging sessions

Imaging parameters and FOVs from previous imaging sessions were used to qualitatively align FOVs during imaging acquisition. Following identification of visually responsive neurons, we identified the same neurons across different conditions using a combination of imregdemons (MATLAB function) and an adapted version of CellReg, a probabilistic approach with a clustering algorithm[27]. Alignment was conducted in MATLAB on the Great Lakes HPC Cluster provided by University of Michigan Advanced Research Computing. Significant shifts in FOVs between conditions were first corrected using imregdemons, with gaussian blurring kernels set at 35 and 55 with 1.53 microns/pixel size, followed by cropping of the edges (40 pixels - x, 20 pixels - y). Neurons were then analyzed using CellReg. If FOVs were significantly different or correction did not yield qualitative alignment, the animal was excluded from cross-day analysis (n = 4 animals included for across-day analysis).

Matched neurons were sorted into 7 groups: neurons that appeared in one state (Fed, FR, or Refed), neurons that appeared in two states (Fed/FR, Fed/Refed, or FR/Refed), and neurons that appeared in all states (Fed, FR, and Refed). Neurons that only appeared in one of the three conditions were excluded further across-day analysis.

### Visually Responsive Neurons

Identified neurons were further sorted based on responsiveness to visual stimuli. To determine visual responsiveness, we compared activity 1s prior to stimulus presentation to activity of a 200-ms sliding window after stimulus onset for the duration of the stimulus. Statistically significant responsiveness was determined using a Wilcoxon signed-rank test with correction for multiple comparisons (*p* < 0.05). Non-visually responsive neurons were excluded from analysis.

Visually responsive neuron responses were then sorted based on stimulus type. All identified visually responsive neurons had a preferred orientation (orientation selectivity) with a majority of visually responsive neurons also having a preferred direction (direction selectivity). Orientation selectivity in our study refers to selectivity to one of the sixteen possible orientation-direction combinations presented, to which the neuron has the greatest responsiveness. The stimulus with the maximal response was identified as the neuron’s “preferred orientation”, while the orthogonal stimulus was identified as the neuron’s “non-preferred orientation”. Individual neuron tuning curves were created using normalized responses to account for variability in response magnitude. To quantitatively measure how selective a neuron was to its preferred orientation, we calculated an index value using the difference in response between the preferred and non-preferred orientation of the response over the total response.

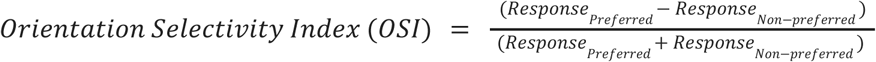

### Response Magnitude

Area under the curve (AUC) was calculated using trapezoidal numerical integration (trapz) in MATLAB on the neuron response during the 2s-stimulus presentation. Full width half max was used to calculate tuning width.

### Signal-to-Noise Index (SNI)

The strength of the response to the stimulus was calculated as the difference between the mean response over the 2s-stimulus presentation (signal) and the mean response 1s before stimulus onset (noise) over the total response (signal + noise). Signal-to-noise ratio was not used due to large variability in neuron responses and negligible noise resulting in large ratio values (30+).

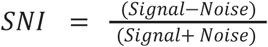

### Fano factor

Trial-to-trial variability divided by the mean response over the 2s-stimulus presentation[28]. Only trial responses to the neurons’ preferred orientation were used. For calculation of fano factor across arousal states, preferred orientation trials were sorted based on arousal state 1s prior to stimulus presentation. Fano factor was calculated for each arousal state for each neuron. Fano factor for arousal states with less than 4 trials were excluded due to insufficient sample size.

### Noise correlations

Shared variability in trial-to-trial responses of pairs of neurons across presentations of the same stimulus[26,28]. Neurons were paired according to orientation preference with every pairwise combination conducted for every orientation. Occasional neurons were excluded if no neuron pairs could be formed for a preferred orientation. For each neuron pair, we calculated correlation between the residuals (difference between the individual trial response over the 2s-stimulus presentation and the mean response over the 2s-stimulus presentation of all preferred orientation trials). For calculation of noise correlations across arousal states, preferred orientation trials were further sorted based on arousal state 1s prior to stimulus presentation. Noise correlations were calculated for each pair of neurons separated by arousal state. Noise correlation for arousal states with less than 4 trials were excluded due to insufficient sample size.

### Declaration of AI-assisted technologies

Generative AI was not used for image processing, writing, or data generation. The authors used AI (ChatGPT-4) for identifying proper statistical analysis. All determined analyses were verified and conducted in MATLAB and Jupyter Notebook with statistical workflow and outputs fully reported.

### Statistics and reproducibility

Statistics tests were performed using MATLAB 2024a and Python with SciPy v1.17.1 library (https://docs.scipy.org/) and statsmodel 0.14.6 library (https://www.statsmodels.org/). All statistical analyses are described in the results, figure legends, or code. All statistical analyses are two-tailed unless otherwise specified and *p* < 0.05 was considered significant. Bonferroni corrections for multiple comparisons were applied and noted where applicable with *p-corrected*. Linear mixed-models (LMM) were conducted in MATLAB with formula for model specification noted in summary statistics. LMM: Outcome ∼ Condition + (1| Animal). P-value and F statistics for LMM are reported in the main analysis. Complete statistical analysis output can be found in the source data supplemental document. Neuron inclusion was determined using Suite2p and manually verified by two human sorters. Low confidence ROIs and non-cell ROIs were excluded from further analysis. Imaging sessions were conducted consistently around the same time period each day. Order for V1 and LVC imaging in each session was randomized.

### Data availability

Imaging data from this study is deposited in the University of Michigan’s Deep Blue Data repository. Data used to generate this paper is provided in the source data.

### Code availability

Custom code used in this paper can be found on Github: https://github.com/alvchiu/SHR_paper

## Results

### Passive viewing of visual stimuli and imaging across metabolic states

TetO-GcaMP6s x Camk2a-Cre mice (n = 8) were surgically implanted with a cranial window over visual cortex and habituated to head-fixation on a running wheel (Fig.1A, B). We presented visual stimuli (drifting gratings) on an LCD monitor placed in front of the mouse’s right eye. Each visual stimulus was presented for 2s followed by a 6s inter-trial interval (∼200 trials/session). Presentation of visual stimulus was randomized with 16 possible orientation-direction combinations (referred to as orientations) (Fig.1C). Passive viewing sessions occurred during three metabolic states: Fed (*ad libitum* feeding), Food-restricted (FR; food-restricted to 85% fed body weight), and Refed (24hrs *ad libitum* feeding after FR session) (Fig.1B). Food-restriction began immediately after fed sessions and mice reached 85% of original body weight in 10-15 days (Fig.1D).

**Figure 1:**
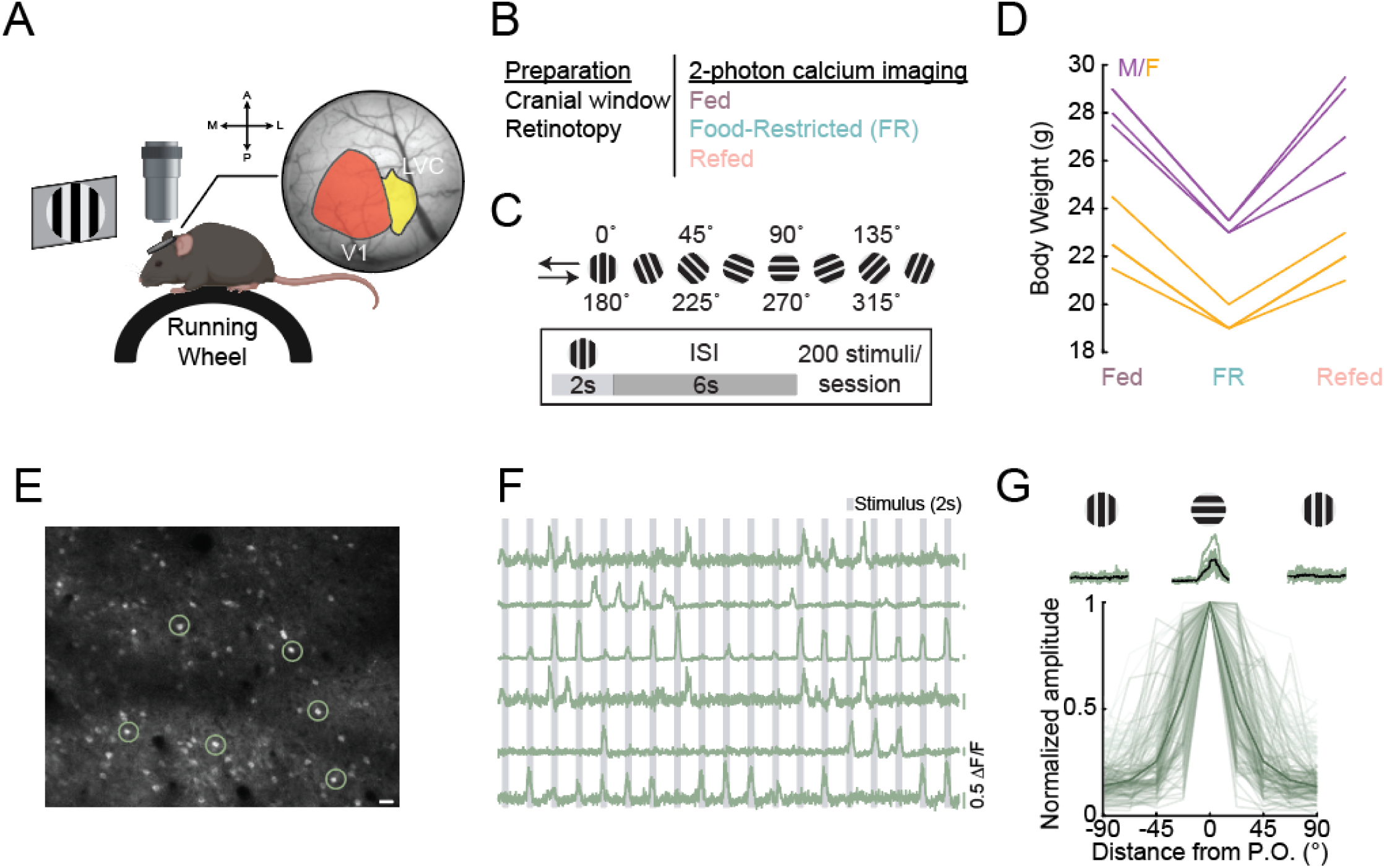
Experimental timeline and *in vivo* two-photon calcium imaging during stimulus presentation. **A.** Schematic of mouse and experimental set-up. A cranial window is surgically implanted over primary visual cortex (V1) and lateral visual cortex (LVC; centered on LM/LI). **B.** Experimental timeline: Two-photon calcium imaging during Fed, Food-Restricted (FR), and Refed states in V1 and LVC (n = 8 mice). **C.** 16 visual stimuli (drifting gratings) are presented for 2s followed by a 6s inter-stimulus interval (ISI). 200 randomized stimuli are presented in each session. **D.** Body weight of animals across imaging sessions. FR imaging occurred after animal body weight was reduced to 85% of original weight. **E.** Representative field-of-view of visual cortex two-photon calcium imaging with visually responsive neurons (circled in green), scale bar is equal to 50μm. **F.** Representative neural traces of neurons identified in **E** responding to visual stimuli (grey). **G.** Top: Individual neuron response separated by visual stimuli. Bottom: Normalized tuning curves of visually responsive neurons from a session, centered around each neuron’s preferred orientation (P.O.).

During each session, we used two-photon calcium imaging to record layer 2/3 pyramidal neurons in primary visual cortex (V1) or lateral visual cortices (LVC; centered on lateromedial (LM)/laterointermediate (LI)) (Fig.1E, F). Regions were identified with retinotopic mapping using widefield epifluorescence imaging (Fig.S1B, C). If either region was not identifiable in the cranial window, the mouse was excluded from the study. V1 and LVC were imaged consecutively in separate sessions (combined ∼400 trials/2 sessions) and the order of imaging was counterbalanced between animals. Visually responsive neurons (neurons responsive to one or more stimuli) were identified in V1 (n = 8, Fed: 1866 neurons, FR: 1476 neurons, Refed: 1408 neurons) and in LVC (n = 8, Fed: 1334 neurons, FR: 1754 neurons, Refed: 1411 neurons). We determined each neurons’ preferred orientation and degree of selectivity (see methods) by comparing responses of all orientations (Fig.1G).

### Food restriction reduces orientation selectivity of visually responsive neurons in both V1 and LVC

Previous work suggests that during states of energy deficit, cortical coding precision in mouse V1 is reduced as a form of energy conservation[1,2]. We first sought to confirm these results using a chronic imaging approach by tracking the same animals across three different metabolic states. We observed a broadening of tuning and a reduction in orientation selectivity (Fig.2A, B) in the FR state in V1. The median orientation selectivity index (OSI) of neurons during the FR state decreased by 16.7% compared to neurons during the Fed state and recovered following refeeding (Fig.2C). Neurons in LVC also display orientation tuning [3] and are responsible for encoding stable representations of stimulus-outcome associations[3,29]. Neurons in LVC had a similar change in tuning properties in response to FR; median OSI of neurons in the FR state decreased by 13.1% compared to neurons during the fed state and recovered following refeeding (Fig.2F). These data support the previously reported reduction in visual acuity during food restriction, and find that changes in tuning properties extend to lateral visual cortical regions.

**Figure 2:**
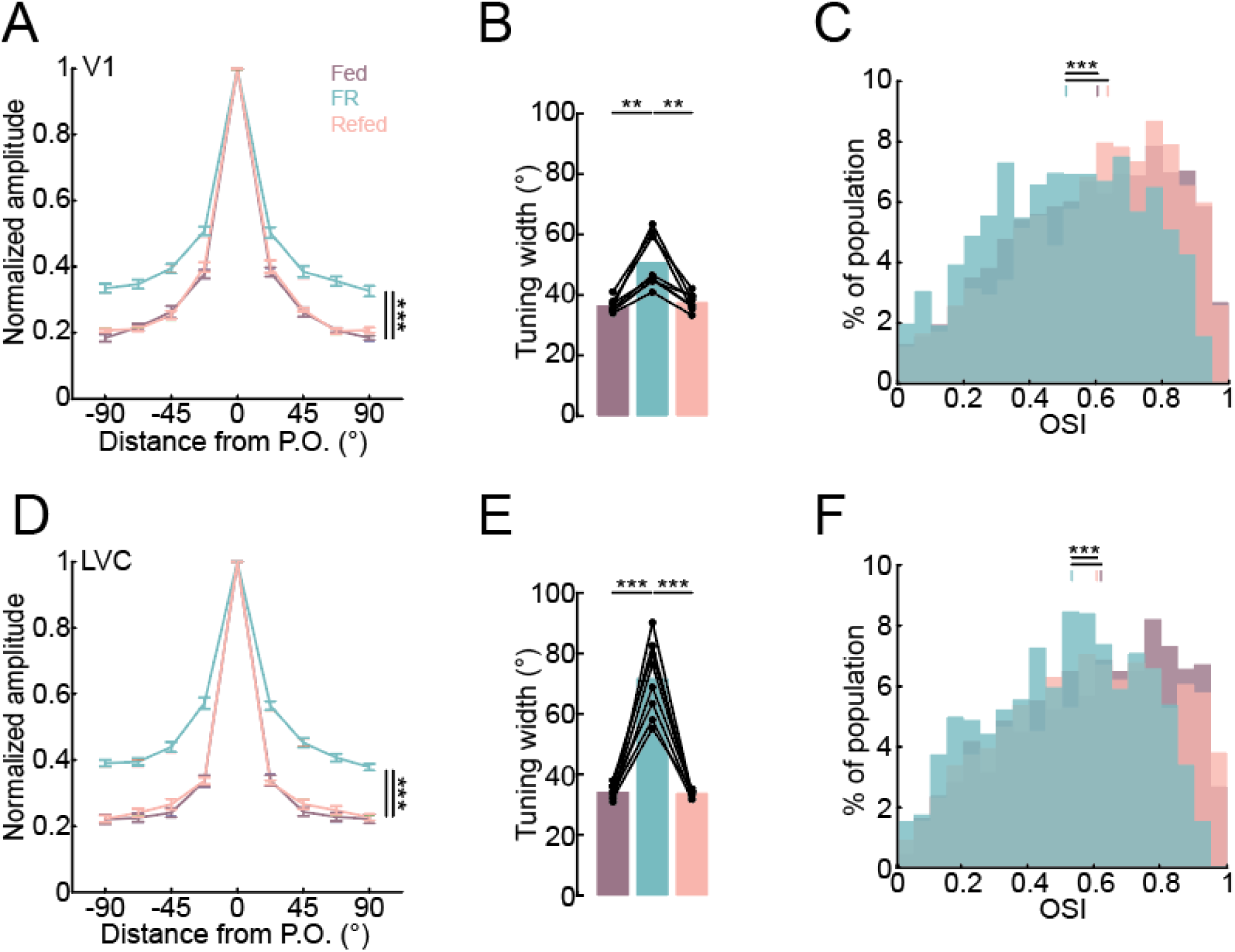
Food restriction reduces orientation selectivity in V1 and LVC. **A.** Mean orientation tuning for neurons in V1 (two-way repeated measures (RM) ANOVA, F = 3823.8, *P* < 0.001; Tukey’s HSD multiple comparisons test, Fed vs. FR *p* < 0.001, FR vs. Refed *p* < 0.001). **B.** Mean tuning width of orientation tuning curves for neurons in V1 (one-way RM ANOVA, F = 22.2, *P* < 0.001; Tukey’s HSD multiple comparisons test, Fed vs. FR *p* = 0.002, FR vs. Refed *p* = 0.007). **C.** Distribution of orientation selectivity of neurons in V1(Kolmogorov-Smirnov (K-S) test, Fed vs. FR *p-corr* < 0.001, FR vs. Refed *p-corr* < 0.001). **D.** Mean orientation tuning for neurons in LVC (two-way RM ANOVA, F = 5957.5, *P* < 0.001; Tukey’s HSD multiple comparisons test, Fed vs. FR *p* < 0.001, FR vs. Refed *p* < 0.001). **E.** Mean tuning width of orientation tuning curve for neurons in LVC (one-way RM ANOVA, F = 72.0 , *P* < 0.001; Tukey’s HSD multiple comparison test, Fed vs. FR *p* < 0.001, FR vs. Refed *p <* 0.001). **F.** Distribution of orientation selectivity of neurons in LVC (K-S test, Fed vs. FR *p-corr* < 0.001, FR vs Refed *p-corr* < 0.001). \**p*<0.05, \*\**p*<0.01, \*\*\**p*<0.001. *P-corr* indicates p-values corrected using Bonferroni correction. N = 8 mice for both V1 and LVC imaging. Total visually responsive neurons in V1 in Fed state (n = 1866), FR state (n = 1476), and Refed state (n = 1408). Total visually responsive neurons in LVC in Fed state (n = 1334), FR state (n = 1754), Refed state (n = 1411). Mean +/- s.e.m.

In a subset of mice, we tested whether shorter term access to food was able to reverse the reduced selectivity caused by FR. Subcortical neurons that drive food seeking can rapidly change their activity in response to food availability[30–32]. If recovery occurred on a faster timescale, based on pre-systemic or pre-ingestive information such as food availability and orosensory feedback, then access to food would immediately result in normal OSI values. Following the FR imaging session, mice were imaged again while having *ad libitum* access to a calorically dense sucrose solution via a lick spout throughout the entire session. Selectivity did not recover during the session, and only fully recovered after 24-hour refeeding (Fig.S2A-B). An additional session was conducted after 2-hours of *ad libitum feeding*, in between the FR and refed state imaging, to align with previous work investigating effects of food restriction on visual processing[2]. In general, we found the effects of 2-hour refeeding to fall somewhere between the FR and refed state (Fig.S2C-H). Feeding activity was not explicitly monitored throughout the refeeding period. We observed a variable increase in body weights after 2-hours with return to baseline body weights after 24hrs of *ad libitum* access to food (Fig.S1D).

To assess whether population level changes in selectivity reflected changes in activity within individual neurons, we tracked OSI changes in individual neurons across metabolic states (Fig.S3A). We first identified unique neurons across all animals in V1 (n = 2219 unique neurons) and LVC (n = 2162 unique neurons), restricting further analysis to only matched neurons appearing during multiple states. In V1, 8.1% of neurons appeared in all states and 25.2% of neurons appeared in two of the three states (Fig.3A). Similarly in LVC, 7.5% of neurons were present and driven by visual stimuli in all states and 33.3% of neurons appeared in two of the three states (Fig.3D). Responses in neurons that were present in all states (V1: Fig.3B, LVC: Fig.3E) recapitulated those changes observed in the overall population: a reduction in orientation selectivity when food-restricted and a recovery in orientation selectivity when refed. In addition, there was little variability across neurons in the OSI dynamics; 79.3% of matched neurons in V1 and 83.9% of matched neurons in LVC had reduced orientation selectivity in the food-restricted state and increased orientation selectivity in the refed state. We qualitatively described these neurons as ‘V-shaped’ in further analysis based on the shape of the OSI change. A minority of neurons either had a continuous decrease (4.4%), a continuous increase (6.2%), or an inverted V-shape (10.1%) (Fig.3C). To quantitatively characterize individual neuron trajectories, we compared observed OSI values against a null distribution generated from 500 random within-neuron permutations of session order (Fig.S4B). Using the null distribution, we reclassified neurons as V-shaped when the fed and FR OSI values exceeded the upper 95% confidence bound of the null distribution, while the intermediate FR OSI value fell below the lower 95% confidence bound. This resulted in 20.7% of neurons in V1 to be characterized as significant V-shaped neurons, with many fewer neurons being significantly inverted-V-shaped (Fig.S4). In LVC, 75.8% of neurons were categorized as V-shape with the remaining neurons having different trajectories (5.6%, 6.8%, 3.7% for the respective categories above) (Fig.3F). 29.2% of neurons in LVC were significantly V-shaped. Matched neurons present in only two of the three states support the data from neurons matched across all three states (Fig. S3). By tracking individual neurons, we identified that changes in orientation selectivity occurs largely at the level of individual neurons as opposed to via a large-scale change in the population of neurons responsive only under a given state, as is seen during locomotion and changes in external context [26,33–35]

**Figure 3:**
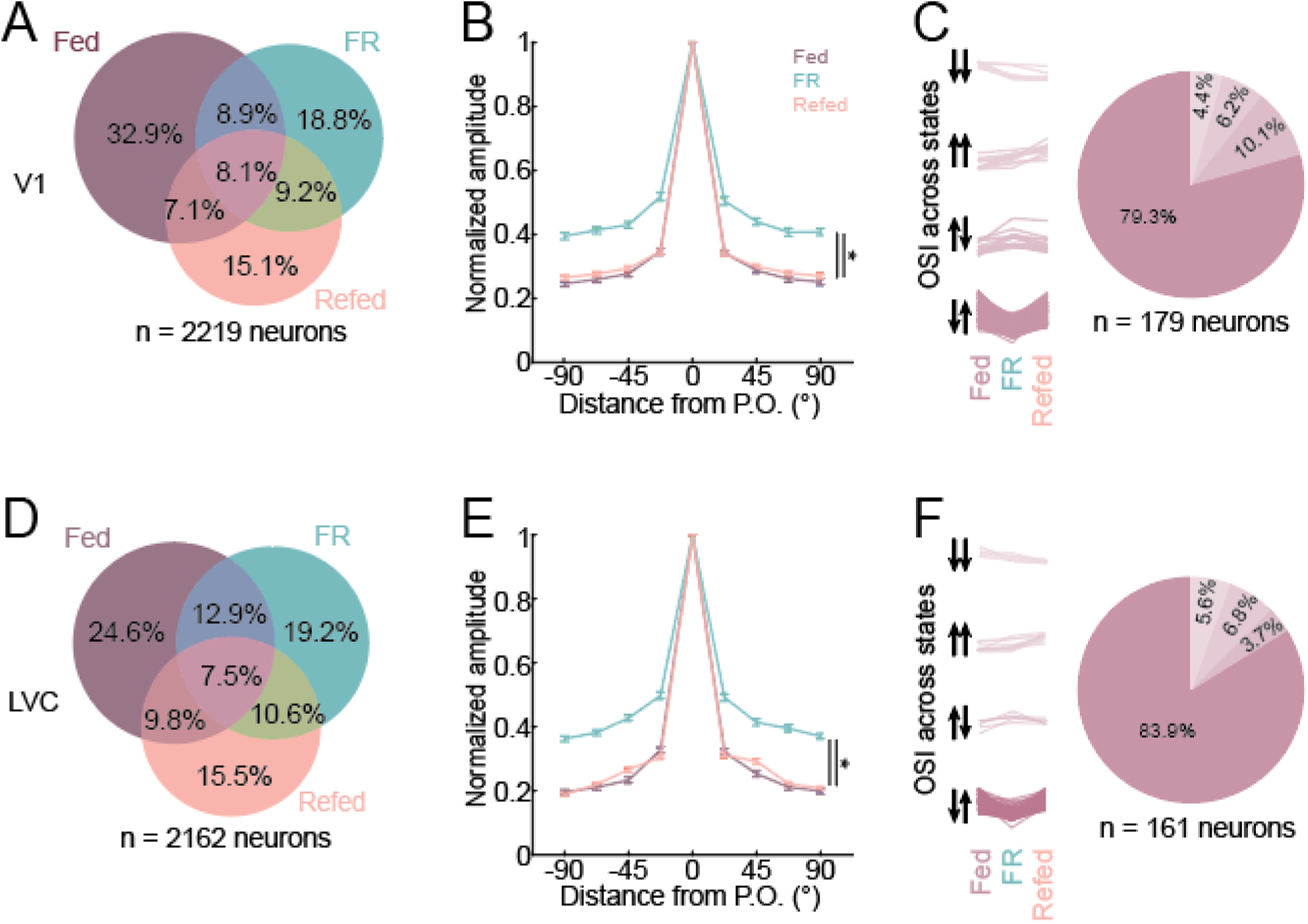
Profiling changes in orientation selectivity in matched neurons across metabolic states. **A.** Matched neurons in V1 across Fed, FR, and Refed states, n = 2219 neurons. **B.** Mean orientation tuning of neurons in V1, matched across all states, n = 179 neurons (paired Wilcoxon signed-rank test, Fed vs. FR *p-corr* < 0.001, FR vs Refed *p-corr* < 0.001). **C.** Left: Change in orientation selectivity in V1 across states in matched neurons, n = 179 neurons. Right: Proportion of each directional change in orientation selectivity from Fed to FR and FR to Refed in matched neurons in V1 across states. **D.** Matched neurons in LVC across Fed, FR, and Refed conditions, n = 2162 neurons. **E.** Mean orientation tuning of neurons in LVC, matched across all states, n = 161 neurons (paired Wilcoxon signed-rank test, Fed vs. FR *p-corr* < 0.001, FR vs. Refed *p-corr* < 0.001). **F:** Left: Change in orientation selectivity of neurons in LVC across states in matched neurons, n = 161 neurons. Right: Proportion of each directional change in orientation selectivity from Fed to FR and FR to Refed in matched LVC neurons across states. \**p*<0.05, \*\**p*<0.01, \*\*\**p*<0.001. *P-corr* indicates p-values corrected using Bonferroni correction. N = 8 mice for both V1 and LVC imaging. Total neurons in V1 in Fed state (n = 1866), FR state (n = 1476), and Refed state (n = 1408). Total neurons in LVC in Fed state (n = 1334), FR state (n = 1754), Refed state (n = 1411). Mean +/- s.e.m.

### Metabolic state modulates other response properties in visual cortex

We then assessed how metabolic state impacts other features of visual processing beyond orientation selectivity. Namely, response magnitude, signal-to-noise, trial-to-trial variability (fano factor), and trial-to-trial variability between neurons (noise correlations)[3,12]. Evoked responses of neurons to visual stimuli (preferred orientation) in the FR state were smaller compared to those observed in the fed and refed states (V1: Fig.4A; LVC: Fig.4E). Noise (spontaneous activity 1s before stimulus presentation) increased in neurons during the FR state, resulting in a modest reduction in signal-to-noise (V1: Fig.4B; LVC: Fig.4F). Collectively, diminished stimulus-evoked responses and increased spontaneous activity contribute to the observed overall decrease in orientation selectivity in V1 and LVC. Neurons in the Fed state across both regions had significantly higher trial-to-trial variability than neurons in the FR state (V1: Fig.4C; LVC: Fig.4G). However, trial-to-trial variability did not fully return to baseline in either region after refeeding. We subsequently examined noise correlations between pairs of neurons that shared the same preferred orientation. Interestingly, noise correlations were marginally, though significantly, reduced in V1 but elevated in LVC during FR (V1: Fig.4D; LVC: Fig.4H).

**Figure 4:**
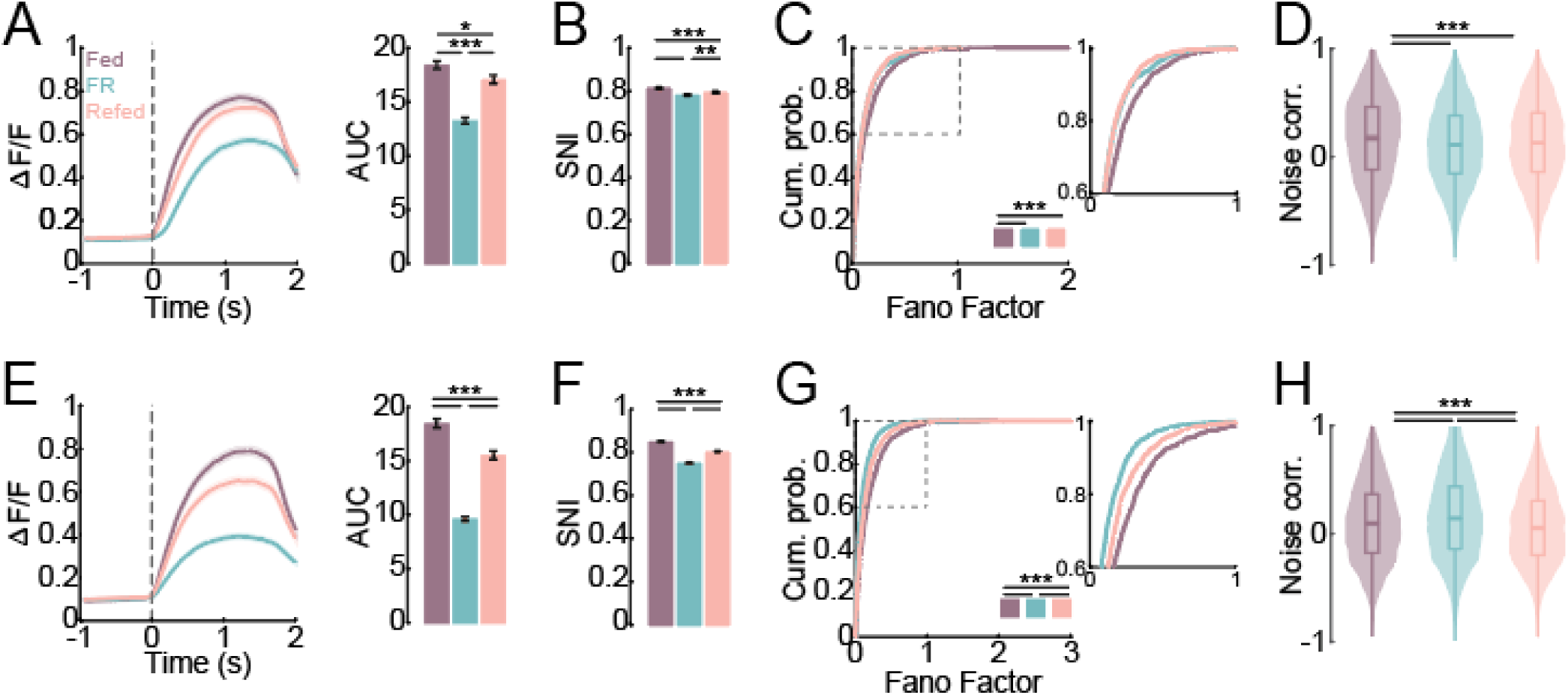
Metabolic state modulates visual responses. **A.** Left: Mean evoked response to visual stimuli of neurons in V1. Dashed line indicates onset of visual stimuli. Right: Mean area under the curve (AUC) of neurons in V1 (linear mixed-effects model (LMM), t = 19.7, *P* < 0.001; Fed vs. FR *p-corr* < 0. 001, FR vs Refed *p-corr* < 0.001, Fed vs. Refed *p-corr* < 0.02). **B.** Mean signal-to-noise index (SNI) of neurons in V1 (LMM, t = 75.98, *P* < 0.001; Fed vs. FR *p-corr* < 0.001, Fed vs. Refed *p-corr* < 0.001, FR vs. Refed *p-corr* = 0.009. **C.** Cumulative probability (cum. prob.) of trial-to-trial variability (fano factor) of neurons in V1 (LMM, t = 13.6, *P* < 0.001; Fed vs. FR *p-corr* < 0.001, Fed vs. Refed *p-corr* < 0.001). Inset depicts the region outlined by dash square. **D.** Noise correlation of neuron pairs in V1, n = Fed: 16036, FR: 10212, Refed: 8801 pairs (LMM, t = 18.3, *P* < 0.001; Fed vs. FR *p-corr* < 0.001, Fed vs. Refed *p-corr* < 0.001). **E.** Left: Mean evoked response to visual stimuli of neurons in LVC. Dashed line indicates onset of visual stimuli. Right: Mean AUC of neurons in LVC (LMM, t = 20.7, *P* < 0.001; Fed vs. FR *p-corr* < 0.001, Fed vs. Refed *p-corr* < 0.001, FR vs. Refed *p-corr* < 0.001). **F.** Mean SNI of neurons in LVC (LMM, t = 101.8, *P* < 0.001; Fed vs. FR *p-corr* < 0.001, FR vs. Refed *p-corr* < 0.001, FR vs. Refed *p-corr* < 0.001. **G.** Cumulative probability of trial-to-trial variability (fano factor) of neurons in LVC (LMM, t = 16.67, *P <* 0.001; Fed vs. FR *p-corr* < 0.001, Fed vs. Refed *p-corr* < 0.001, Fed vs. Refed *p-corr* < 0.001). **H.** Noise correlations of neuron pairs in LVC, n = Fed: 8514, FR: 14527, Refed: 10504 pairs (LMM, t = 5.6291, *P* < 0.001; Fed vs. FR *p-corr* < 0.001, FR vs. Refed *p-corr* < 0.001, Fed vs. Refed *p-corr* < 0.001). \**p*<0.05, \*\**p*<0.01, \*\*\**p*<0.001. *P-corr* indicates p-values corrected using Bonferroni correction. N = 8 mice for both V1 and LVC imaging. A,B,C,E,F,G analysis was conducted on individual neurons from each state. Total neurons in V1 in Fed state (n = 1866), FR state (n = 1476), and Refed state (n = 1408). Total neurons in LVC in Fed state (n = 1334), FR state (n = 1754), and Refed state (n = 1411). Mean +/- s.e.m.

### Metabolic state impacts arousal

We collected pupil and running activity as an index of arousal state, which each impact cortical excitability and responses to visual stimuli [4,11,12,14,15,34,35] (Fig.5A). We first assessed whether there were differences in pupil and running activity across metabolic states. We observed a 22% increase in median pupil diameter between Fed and FR states (Fig.5B). Following refeeding, pupil diameter decreased back to baseline (Fig.5B). Mice in the Fed and Refed state were running for approximately half the duration of each session, but mice in the FR state had significantly reduced locomotion (Fig.5C). Although hunger increases food-seeking and exploratory behaviors, decreased running behavior was plausible as chronic food-restriction and can also reduce activity as a form of energy conservation, particularly in the absence of food-related stimuli[18,36,37].

**Figure 5:**
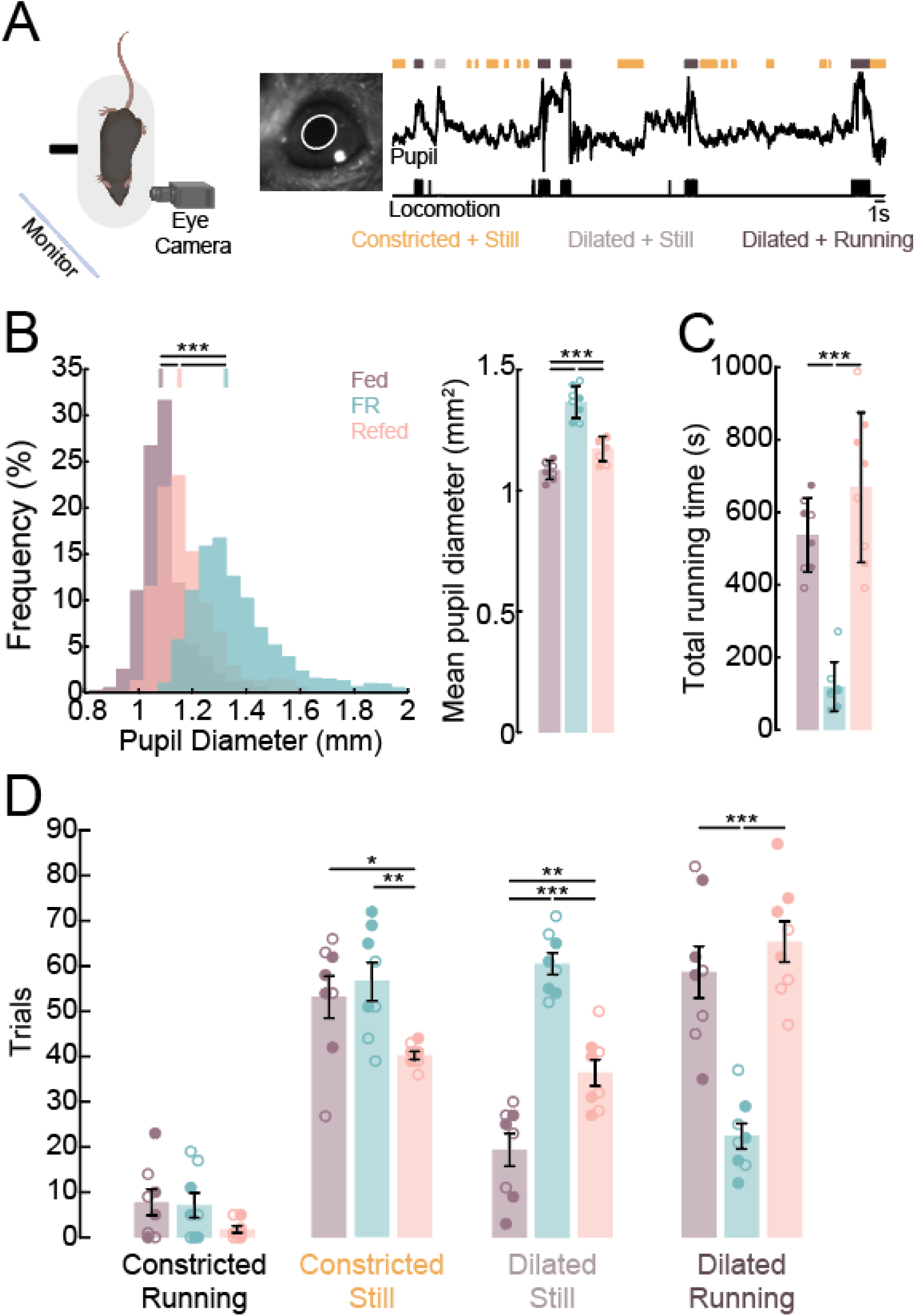
Pupil size and running activity change across metabolic states. **A.** Left: Schematic of experimental setup for pupil and running recording, non-stimulus eye activity, and running activity (running wheel revolutions are recorded throughout the session). Right: Representative trace of aligned pupil activity with running (constricted+still, dilated+still, dilated+running). **B.** Left: Pupil diameter (mm) in combined pupil recordings (K-S test, Fed vs. FR *p-corr* < 0.001, FR vs. Refed *p-corr* < 0.001, Fed vs. Refed *p-corr* < 0.001). Right: Mean pupil diameter (mm) (Welch’s *t*-test, Fed vs. FR *p-corr* < 0.001, FR vs. Refed *p <* 0.001, Fed vs Refed *p-corr* < 0.001). **C.** Total running time (two-sample t-test, Fed vs. FR *p-corr* < 0.001, FR vs. Refed *p-corr* < 0.001). **D.** Arousal state prior to stimulus onset (two-sample *t*-test: Constricted + Still: Fed vs. Refed *p-corr* = 0.04, FR vs. Refed *p-corr* = 0.007; Dilated + Still: Fed vs. FR *p-corr* < 0.001, FR vs. Refed *p-corr* < 0.001; Dilated + Still: Fed vs. FR *p-corr* < 0.001, Fed vs. Refed *p-corr* = 0.007, FR vs. Refed *p-corr* < 0.001. \**p*<0.05, \*\**p*<0.01, *** *p*<0.001. *P-corr* indicates p-values corrected using Bonferroni correction. N = 8 imaging sessions with pupil and locomotion recordings. Closed markers represent V1 imaging sessions. Open markers represent LVC imaging sessions. Mean +/- s.e.m.

To more holistically describe the behavioral state of the mouse prior to stimulus onset, we combined pupil size and running activity into four categories: pupil dilation/pupil constriction X still/running. Periods of running with constricted pupil (Constricted-Running) were rare, and were subsequently determined to be blinking based on further video analysis, so this category is not included in future analysis. Trials were then categorized as having a constricted pupil with no running (Constricted-Still), or dilated pupil with (Dilated-Running) or without (Dilated-Still) running. These results align with previous studies suggesting locomotion requires arousal but arousal does not necessarily require locomotion[4,12]. In agreement with individual analysis of pupil and running activity, mice in the FR state had more periods of pupil dilation without running, while mice in the Fed and Refed states had more periods of pupil dilation with running (Fig.5D). This data demonstrates that metabolic state has a profound effect on baseline arousal, which could underlie some of the observed effects on visual acuity and selectivity.

### Arousal state impacts sensory responses

We then assessed how arousal state at stimulus onset might impact features of visual processing. Trials with periods of pupil dilation preceding stimulus onset displayed greater orientation selectivity compared to those with pupil constriction, with a marginal increase if the mouse was also running (V1: Fig.6A; LVC: Fig.6D). Arousal effects on other aspects of visual processing were predominantly mediated by running behavior; there were few differences in responses between trials preceded by pupil constriction or dilation when the mouse was not running. However, when trials were preceded by periods with running and pupil dilation we observed increases in response magnitude, decreases in SNI, and reduced trial-to-trial variability. (V1: Fig.6B; LVC: Fig.6D) (V1: Fig.6C; LVC: Fig.6F). (V1: Fig.6G; LVC: Fig.6I). We observed an increase in noise correlations in neurons in V1 (Fig.6H) and a decrease in noise correlations in LVC (Fig.6J). These data confirm our previous results, and those of others, that arousal state can have a profound impact on visual processing. They also suggest that accounting for arousal state when making comparisons across other conditions is imperative, in particular as we have shown that metabolic states impact arousal.

**Figure 6:**
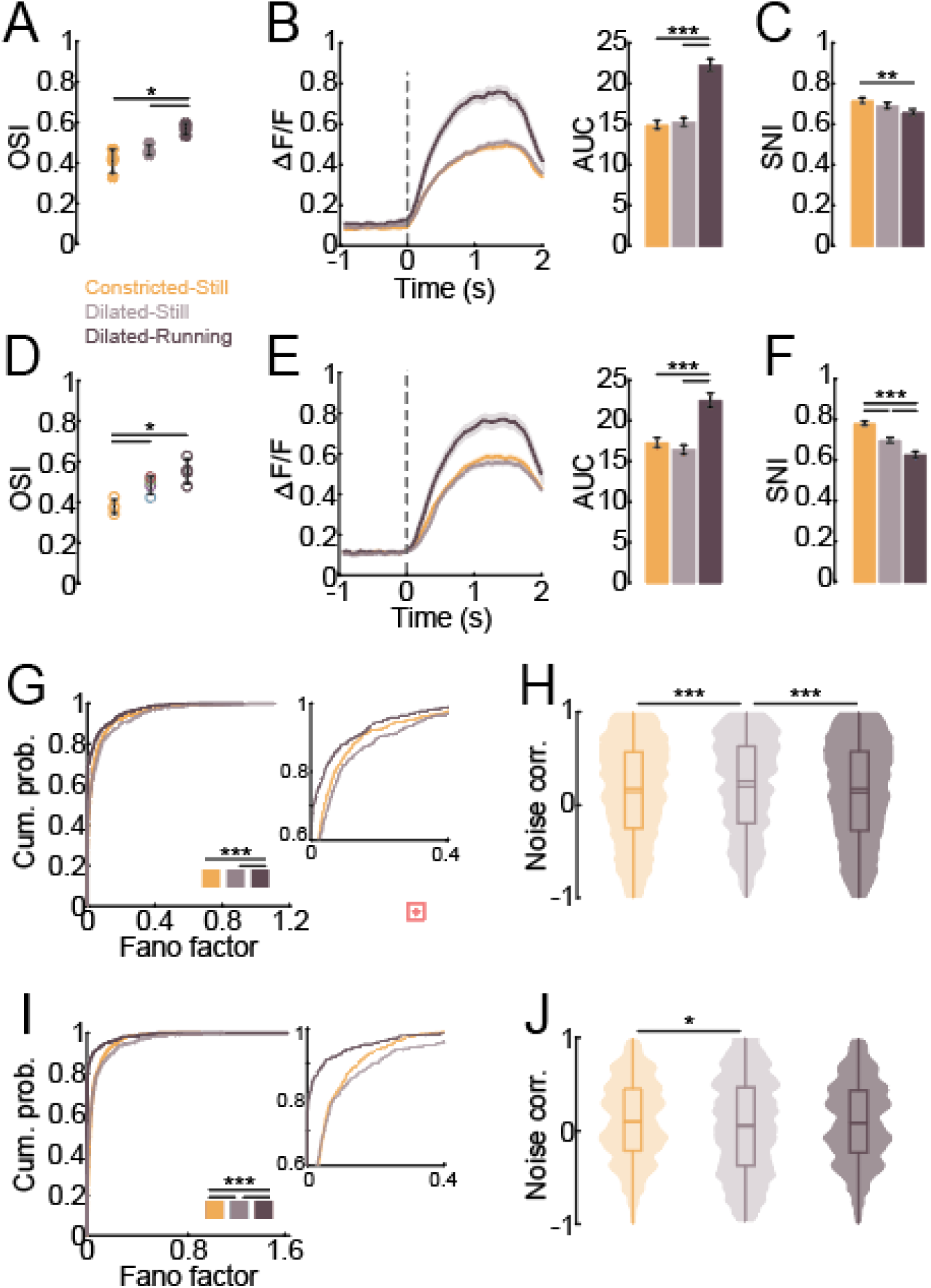
Arousal state modulates orientation selectivity and visual responses. **A.** Changes in orientation selectivity of neurons in V1 across arousal states (Constricted+Still (orange), Dilated+Still (light brown), Dilated+Running (dark brown) (Repeated-measures model (RM), F = 23.7, *P* = 0.001; Tukey’s HSD multiple comparisons test, Constricted+Still vs. Dilated+Running *p* = 0.013, Dilated+Still + Dilated+Running *p* = 0.031). **B.** Left: Mean evoked response to visual stimuli of neurons in V1, separated by arousal state. Dashed line indicates onset of visual stimuli. Right: Mean area under the curve (AUC) of neurons in V1, separated by arousal state (LMM, t = 4.07, *P* < 0.001; Constricted+Still vs. Dilated+Running *p-corr* < 0.001, Dilated+Still vs. Dilated+Running *p-corr* < 0.001). **C.** Mean signal-to-noise index (SNI) of neurons in V1, separated by arousal state (LMM, t = 10.35, *P* < 0.001; Constricted+Still vs. Dilated+Running *p-corr* = 0.006). **D.** Change in orientation selectivity of neurons in LVC across arousal states (Constricted+Still (orange), Dilated+Still (light brown), Dilated+Running (dark brown). RM, F = 21.71, *P* = 0.002; Tukey’s HSD multiple comparisons test, Constricted+Still vs. Dilated+Still *p* = 0.021, Dilated+Still vs. Dilated+Running *p* = 0.026. **E.** Left: Mean evoked response to visual stimuli of neurons in LVC, separated by arousal state. Dashed line indicates onset of visual stimuli. Right: Mean area under the curve of neurons in LVC, separated by arousal state (LMM, t = 5.52, *P* < 0.001; Constricted+Still vs. Dilated+Running *p-corr* < 0.001, Dilated+Still vs. Dilated+Running *p-corr* < 0.001). **F.** Mean SNI of neurons in LVC, separated by arousal state (LMM, t = 14.45, *P* < 0.001; Constricted+Still vs. Dilated+Still *p-corr* < 0.001, Constricted+Still vs. Dilated+Running *p-corr* < 0.001, and Dilated+Still vs. Dilated+Running *p-corr* < 0.001). **G.** Cumulative probability (cum. prob.) of trial-to-trial variability (fano factor) of neurons in V1, separated by arousal state (LMM, t = 19.50, *P* < 0.001; Constricted+Still vs. Dilated+Running *p-corr* < 0.001, Dilated+Still vs. Dilated+Running *p-corr* < 0.001). **H.** Noise correlations of neuron pairs in V1, n = Constricted+Still: 2179, Dilated+Still: 1602, Dilated+Running: 3049 pairs (LMM, t = 12.55, *P* < 0.001, Constricted+Still vs. Dilated+Still *p-corr* < 0.001, Dilated+Still vs. Dilated+Running *p-corr* < 0.001). **I.** Cumulative probability of trial-to-trial variability (fano factor) of neurons in LVC, separated by arousal state (LMM, t = 14.05, *P <* 0.001; Constricted+Still vs. Dilated+Still *p-corr* < 0.001, Constricted+Still vs. Dilated+Running *p-corr* < 0.001, Dilated+Still vs. Dilated+Running *p-corr* < 0.001). **J.** Noise correlations of neuron pairs in LVC, n = Constricted+Still: 762, Dilated+Still: 1143, Dilated+Running: 1102 pairs (LMM, t = 6.17, *P* < 0.001, Constricted+Still vs. Dilated+Still *p-corr* = 0.021). \**p*<0.05, \*\**p*<0.01, \*\*\**p*<0.001. *P-corr* indicates p-values corrected using Bonferroni correction. N = 8 imaging sessions with pupil and locomotion recordings. A,D analysis was conducted on individual animals. B,C,E,F,G,I analysis was conducted on individual neurons from each state. Total neurons in V1: n = 635. Total neurons in LVC: n = 683. Mean +/- s.e.m. N = 4 mice

### Arousal state does not underlie the effects of metabolic state on visual responses

As arousal state is modulated by metabolic state and significantly alters responses to visual stimuli in both V1 and LVC; it is possible that the effects of metabolic states on visual processing could in part be due to changes in arousal. To account for this, we first compared orientation selectivity of neurons across metabolic states when matching trials by pupil size. We observed that the main effect of metabolic state on selectivity persisted when controlling for pupil size (Fig.7A). We then compared selectivity across metabolic states when controlling for running, finding that during both still (Fig.7B) and running conditions (Fig.7C) the metabolic effects on selectivity persisted. Overall, orientation selectivity was highest when trials were preceded by periods with pupil dilation and running, however, the trend of reduced selectivity during FR was observed regardless of arousal state (Fig.7D). The reduced orientation selectivity during food restriction persisted after controlling for arousal states, demonstrating that metabolic state influences sensory coding independently of its effects on arousal.

**Figure 7:**
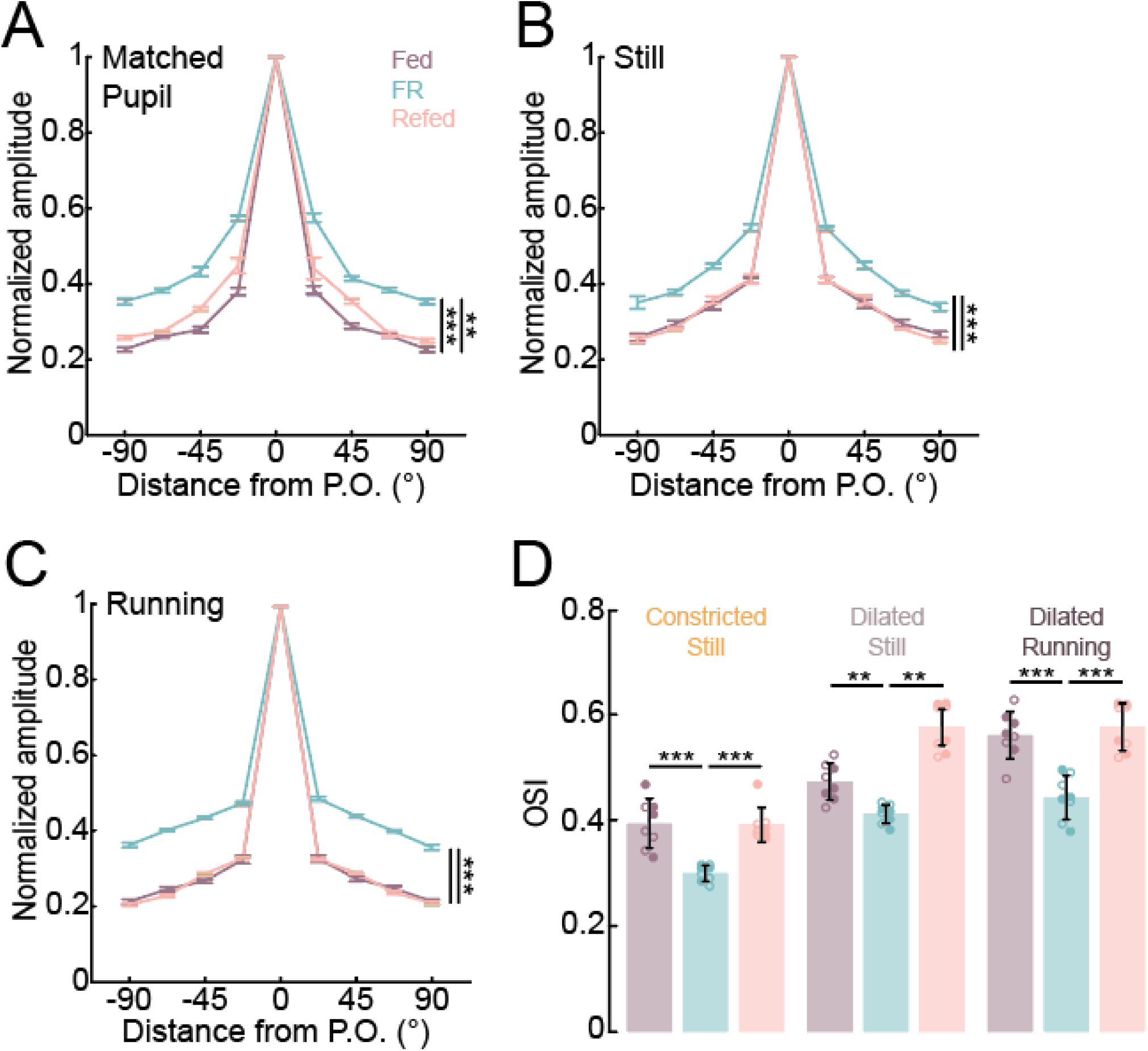
Arousal state-dependent changes do not underlie metabolic state-dependent changes in orientation selectivity. **A.** Mean orientation tuning of neurons, matched trials for pupil size (three-factor RM ANOVA, F = 119.85, *P* < 0.001; Tukey’s HSD multiple comparisons test, Fed vs. FR *p* = 0.002, FR vs. Refed *p* < 0.001). **B.** Mean orientation tuning of neurons, when the mouse was stationary (three-factor RM ANOVA, F = 885.36, *P* < 0.001; Tukey’s HSD multiple comparisons test, Fed vs. FR *p* < 0.001, FR vs. Refed *p* < 0.001). **C.** Mean orientation tuning of neurons during running (three-factor RM ANOVA, F = 548.40, *P* < 0.001; Tukey’s HSD multiple comparisons test, Fed vs. FR *p* < 0.001, FR vs. Refed *p* < 0.001). **D.** Orientation selectivity across metabolic state and arousal state (LMM within arousal state, t = 34.92, *P* < 0.001; Constricted+Still: Fed vs. FR *p* < 0.001, FR vs. Refed *p* < 0.001; Dilated+Still: Fed vs. FR *p* < 0.001, FR vs. Refed *p* < 0.001; Dilated+Running: Fed vs. FR *p* < 0.001, FR vs. Refed *p* < 0.001, \**p*<0.05, \*\**p*<0.01, \*\*\**p*<0.001. *P-corr* indicates p-values corrected using Bonferroni correction. N = 8 imaging sessions with pupil locomotion recordings. Open markers represent LVC imaging sessions, closed markers represent V1 imaging sessions. A,B,C analysis was conducted on individual neurons, combined from V1 and LVC regions . Mean +/- s.e.m.

## Discussion

Here we show that both primary and lateral visual association cortex single neuron responses are sensitive to changes in internal states, namely metabolic and arousal state. Using chronic two-photon calcium imaging, we observed that individual V1 neurons tracked across fed, food restricted, and refed conditions demonstrated the same reduction in orientation selectivity during food restriction as when examining the whole population. These findings corroborate whole-cell patch-clamp recordings which showed that, under conditions of energy deficit, neurons reduce ATP consumption while maintaining relatively normal action potential firing rates but at the expense of coding precision[2]. Neurons in LVC also had reduced orientation selectivity under food restriction and comparable changes in other cortical response properties. We anticipated some regional differences based on the distinct roles and response properties of V1 and LVC. LVC is important for identification of visual food cues in hungry mice, with specific ensembles of neurons reliably responding to food-associated stimuli[29], suggesting that these neurons may need to be more robust to changes in metabolic state. One possible explanation is that passively viewing neutral stimuli is sufficient to induce modulation from arousal and metabolic states, while a motivationally relevant sensory input, such as a food predicting cue, is needed to drive diverging neural responses between V1 and LVC. Another is that our imaging was centered primarily on the lateromedial (LM) and laterointermediate (LI) areas (both exhibit robust orientation selectivity[38–40]) which receive strong feedforward input from V1. These data suggest that the majority of L2/3 visual cortical neurons, and indeed the majority of sensory cortical neurons, may be similarly modulated by changing metabolic state.

It is well documented that arousal modulates responses in the visual cortex, with early work showing that running could cause gain modulation in individual V1 neurons [15]. Using a refined categorization of arousal state, we identified arousal-dependent changes in visual processing in both V1 and LVC. Pupil dilation during running behavior produced the greatest response increase. However, this increase was accompanied by elevated pre-stimulus activity, resulting in a reduced signal-to-noise. Our findings generally are consistent with previous reports[10–12,14,41–43] showing that pupil size and locomotion can modulate cortical neuronal responses. When in a state of energy deficit, animals adapt to conserve energy. Initially hunger can promote increased locomotion and exploratory behaviors to facilitate food seeking[18,44–46], but movement is energetically costly. Under more prolonged food restriction, studies report reduced locomotion under severe food-restriction [19] or during semi-starvation [37,47]. In our study, mice exhibited prolonged periods of reduced voluntary wheel running and longer periods of pupil dilation. After refeeding, voluntary wheel running was restored and mice had longer periods of pupil constriction, independent of stimulus presentation.

Internal states do not exist in isolation; rather, they are often competing or reinforcing one another to influence neural activity and behavioral output[48,49]. Metabolic state had clear effects on arousal state and, importantly, we show that arousal state can affect orientation selectivity in both V1 and LVC, suggesting that the effects of metabolic state could be influenced by the changes in arousal state. However, we found that even when controlling for pupil diameter and locomotion within metabolic condition, we still observed a similar reduction in orientation selectivity during the food-restricted condition in V1 and LVC. Together, these findings indicate that metabolic and arousal states have large modulatory effects on visual processing, but that they work independently to impact selectivity.

Other recent work has demonstrated that when changing an internal or external context, neuronal responses in the visual cortex can remain consistent at a population level but with a large-scale change in the neurons that respond to stimuli. In mice performing visual discrimination tasks, both running and the introduction of an external threat could result in a largely orthogonal population of neurons responding to the same visual cues [26,33]. Learning can also orthogonalize representations, cause previously unresponsive neurons to begin responding, or shift their preferences towards a salient stimulus[5,26,50,51]. The changes induced here, an internal change in energy balance, did result in some non-overlapping populations of neurons responding across states but, given the long duration of the intervention, much of this could be due to representational drift[52–54]. Nonetheless, all comparisons of neurons matched across 2 or 3 metabolic conditions showed a similar reduction in selectivity.

Many studies examining visual cortical responses employ food- or water-restriction to motivate subjects to maintain engagement[3,55–57]. Our data suggests that food restriction alters endogenous response properties to simple stimuli both directly, by modulating energy use in these neurons, and indirectly, through changing running and pupil dilation. Furthermore, a recent study demonstrated that hunger state can impact subcortical readouts of stimulus salience, even to stimuli not related to food availability; AgRP neurons in the basal hypothalamus that are highly active when in energy deficit to drive food seeking also act to suppress threat and salience-related dopamine signalling in the striatum[46]. Altogether these findings suggest that careful consideration of both metabolic and arousal state (as well as other internal states and external contexts) is imperative to understanding how sensory cortices encodes environmental stimuli.

## Abbreviations List

V1: Primary visual cortex
LVC: Lateral visual cortex
Vis. Stim.: Visual stimuli
ISI: Inter-session interval
b.w.: Body weight
FR: Food-restricted
RM: Repeated measures
KS: Kolmogorov-smirnov
Tukey’s HSD: Tukey’s honestly significant difference
OSI: Orientation selectivity index
P.O.: Preferred orientation
P-corr: p-corrected
Cum. prob.: Cumulative probability

## Conflict of Interest statement

The authors declare no competing financial interests.

## Acknowledgments

We thank Brandon Toth, Warren Yacawych, and other members of the Burgess Lab for helpful discussion and review. This work was supported by 1F31 DA062422-01A1 (A.S.C.), 5T32DA007281-27 (A.S.C.), 2T32DA007281-26A1 (A.S.C.), R01DK129366 (C.R.B.), Matilda Ziegler Foundation for the Blind Award (C.R.B.).

## Author contributions

ASC and CRB designed research; ASC, EMF, JYY, AGG performed research; ASC and EMF analyzed data; ASC and CRB wrote the paper.

## Supplemental Figures

**Supplemental Figure 1:**
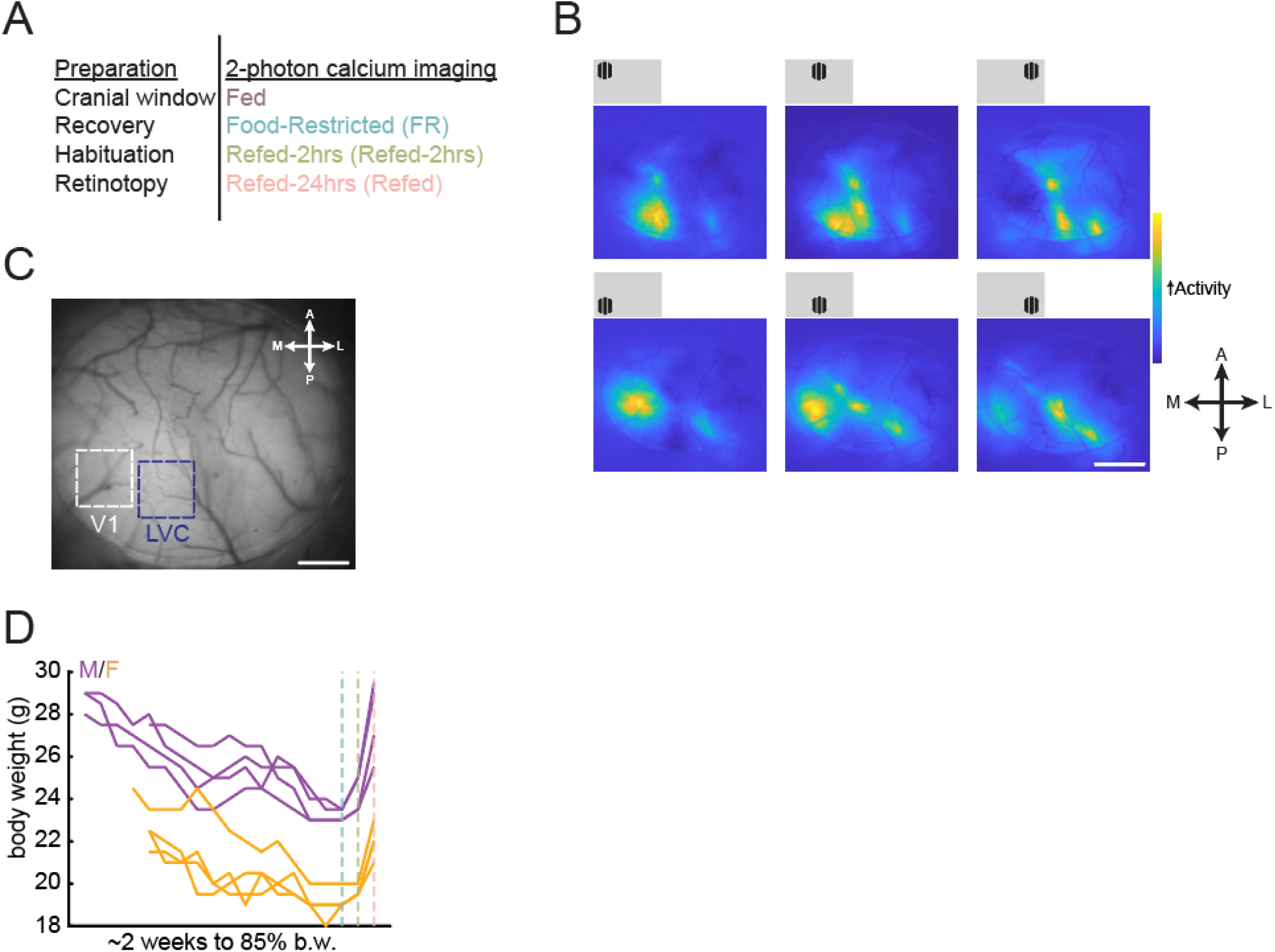
Expanded experimental timeline and identification of imaging regions. **A.** Detailed experimental timeline: After recovery from implantation of cranial window, animals were habituated to head-fixation before retinotopic imaging. **B.** Epiflorescence widefield imaging of cranial window to determine location of V1 and LVC. 90° drifting gratings were presented at six locations on the monitor (10-15 repetitions per location). Animals were excluded from the study if either region was unidentifiable.The scale bar is equal to 1mm. **C.** Both regions were identified in widefield imaging and used as a guide to image the same neurons across days. Each region was first aligned on the XY plane under epiflorescence before switching to two-photon calcium imaging and descending on the Z-plane. The scale bar is equal to 1mm. **D.** Food-restricted state was determined by change in body weight. In the Fed state, animals were given *ad libitum* access to food. Following Fed state imaging, animals were moved to a new cage and food-restricted to 85% body weight (b.w.). The average time to reach criteria was approximately 2 weeks. Dashed lines indicate imaging sessions.

**Supplemental Figure 2:**
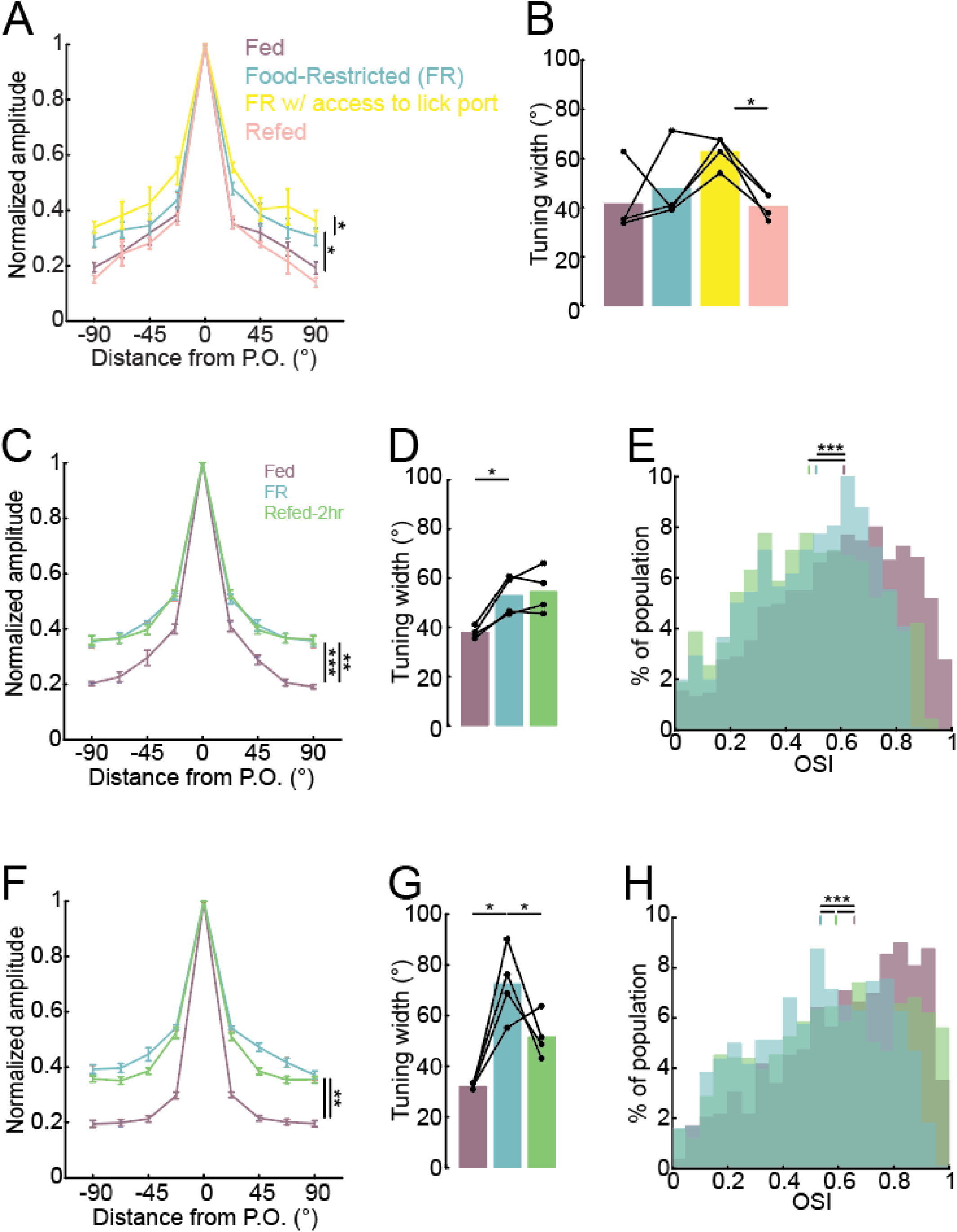
Short-term refeeding is insufficient to restore orientation selectivity. **A.** A separate cohort of mice was trained to receive liquid reward through a lickspout (n = 4) (Fig. S2A and S2B). After the FR imaging session, mice were given *ad libitum* access to a lick spout dispensing a 10% sucrose solution. Fig. S2C-H data is from mice from the main study. Mean orientation tuning of neurons in V1 (two-way RM ANOVA, F = 1567.34, *P* < 0.001; Tukey’s HSD multiple comparisons test, FR vs. FR w/ access to lickspout *p* = 0.048, FR w/ access to lickspout vs. Refed *p* = 0.049). **B.** Mean tuning width of orientation tuning curves for neurons in V1 (one-way RM ANOVA, F = 3.34, *P* = 0.069; Tukey’s HSD multiple comparisons test: FR w/ access to lickspout vs. Refed *p* = 0.028). **C.** In general, 2h Refed effects were between FR and 24h Refed. Food intake during the 2h window was not quantified, and weight gain was variable across mice (see Figure S1), perhaps resulting in more subtle effects in V1 vs. previous findings using different approaches. Mean orientation tuning of neurons in V1 (two-way RM ANOVA, F = 1644.15, *P* < 0.001; Tukey’s HSD multiple comparisons test, Fed vs FR *p* < 0.001, Fed vs. Refed-2hr *p* = 0.008). **D.** Mean tuning width of orientation tuning curves for neurons in V1 (one-way RM ANOVA, F = 16.23, *P* = 0.003; Tukey’s HSD multiple comparisons test, Fed vs. FR *p* = 0.037). **E.** Distribution of orientation selectivity of neurons in V1 (K-S test, Fed vs. FR *p-corr* < 0.001, FR vs. Refed-2hr *p-corr* < 0.001 **F.** Mean orientation tuning for neurons in LVC (two-way RM ANOVA, F = 7575.16, *P* < 0.001; Tukey’s HSD multiple comparisons: Fed vs. FR *p* = 0.002, FR vs. Refed-2hr *p* = 0.006). **G.** Mean tuning width of orientation tuning curves for neurons in V1 (one-way RM ANOVA, F = 13.05, *P* = 0.006, Tukey’s HSD multiple comparisons test, Fed vs. FR *p* = 0.025, FR vs. Refed-2hr *p* = 0.047). **H.** Distribution of orientation selectivity of neurons in LVC (K-S test, Fed vs. FR *p-corr* < 0.001, Fed vs. Refed-2hr *p-corr* < 0.001, FR vs. Refed-2hr *p-corr* < 0.001). \**p*<0.05, \*\**p*<0.01, \*\*\**p*<0.001. *P-corr* indicates p-values corrected using Bonferroni correction. N = 4 mice for both V1 and LVC imaging. Total neurons in V1 in Fed (n = 893), Food-Restricted (n = 939), and Refed-2hrs (n = 837). Total neurons in LVC in Fed (n = 914), FR (n = 957), Refed-2hr (n = 902). Mean +/- s.e.m.

**Supplemental Figure 3:**
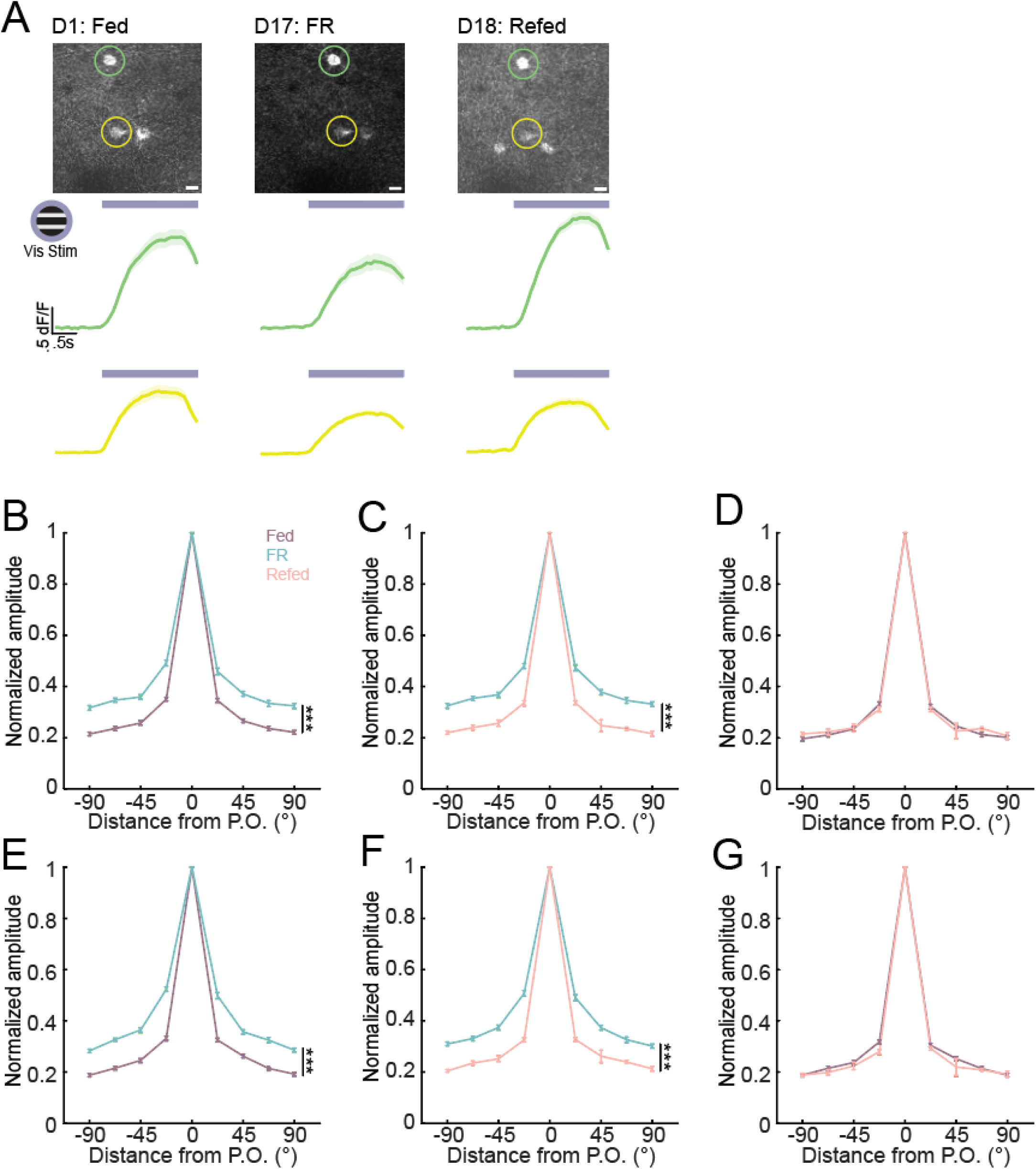
Matching neurons across metabolic states. **A.** Imaging sessions within each animal were aligned to identify the same neurons in each state. **B-G.** Mean orientation tuning of matched neurons in two of three states: **B.** V1, Fed vs. FR (Wilcoxon signed-rank test: *p* < 0.001). **C.** V1, FR vs. Refed (Wilcoxon signed-rank test: *p* < 0.001). **D.** V1, Fed vs. Refed **E.** LVC, Fed vs. FR (Wilcoxon signed-rank test: *p* < 0.001). **F.** LVC, FR vs Refed (Wilcoxon signed-rank test: *p* < 0.001). **G.** LVC, Fed vs. Refed \**p*<0.05, \*\**p*<0.01, \*\*\**p*<0.001. N = 4 mice for matched neuron analysis. Total matched neurons in V1 in Fed/FR (n = 198), FR/Refed (n = 203), and Fed/Refed (n = 158). Total neurons LVC in Fed/FR (n = 279), FR/Refed (n = 229), Fed/Refed (n = 212). Mean +/- s.e.m.

**Supplemental Figure 4:**
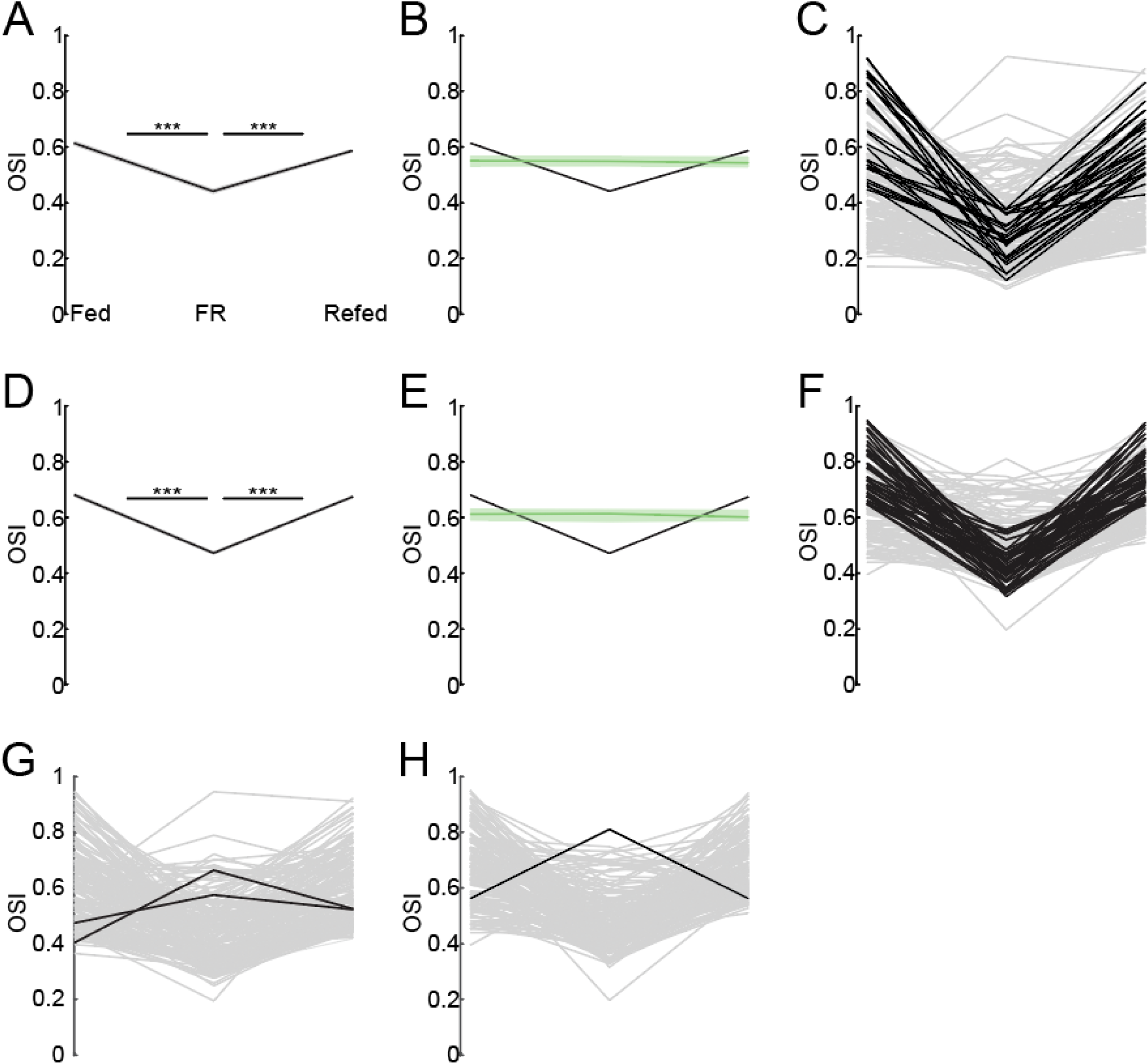
Characterizing neurons matched across metabolic states. **A.** Matched V1 neurons across states: V1 neurons reduce selectivity in FR state and recover in Refed state (paired *t*-test, Fed vs. FR: t = 10.40, *P-corr* < 0.001, FR vs. Refed: t = -11.97, *P-corr* < 0.001). **B.** Null distribution (green) was generated by shuffling matched V1 neuron OSIs 500 times. Shaded green indicates the 95% confidence interval of the shuffled values, and the black line denotes the observed value. **C.** Identification of true “V-shaped” neurons: Neurons that lie above the upper bound of the 95% confidence interval for Fed and Refed state, and below the lower bound of the 95% confidence interval for FR state. N = 37/179 neurons. **D.** Matched LVC neurons across states: LVC neurons reduce selectivity in FR state and recover in Refed state. **E.** Null distribution (green) of shuffled LVC neurons (paired *t*-test, Fed vs. FR: t = 14.98, *P-corr* < 0.001, FR vs. Refed: t = -16.84, *P-corr* < 0.001). **F.** Identification of true “V-shaped” LVC neurons, N = 47/161 neurons. **G.** Identification of true “inverted V-shaped” V1 neurons: Neurons that lie below the lower bound of the 95% confidence interval for Fed and Refed state, and above the upper bound of the 95% confidence interval for FR state, N = 2/179 neurons **H.** Identification of true “inverted V-shaped” LVC neurons, N = 1/161 neurons. \**p*<0.05, \*\**p*<0.01, \*\*\**p*<0.001 N = 4 mice for matched neuron analysis. Total V1 matched neurons (n = 179 neurons). Total LVC matched neurons (n = 161 neurons). Mean +/- s.e.m.

**Supplemental Figure 5:**
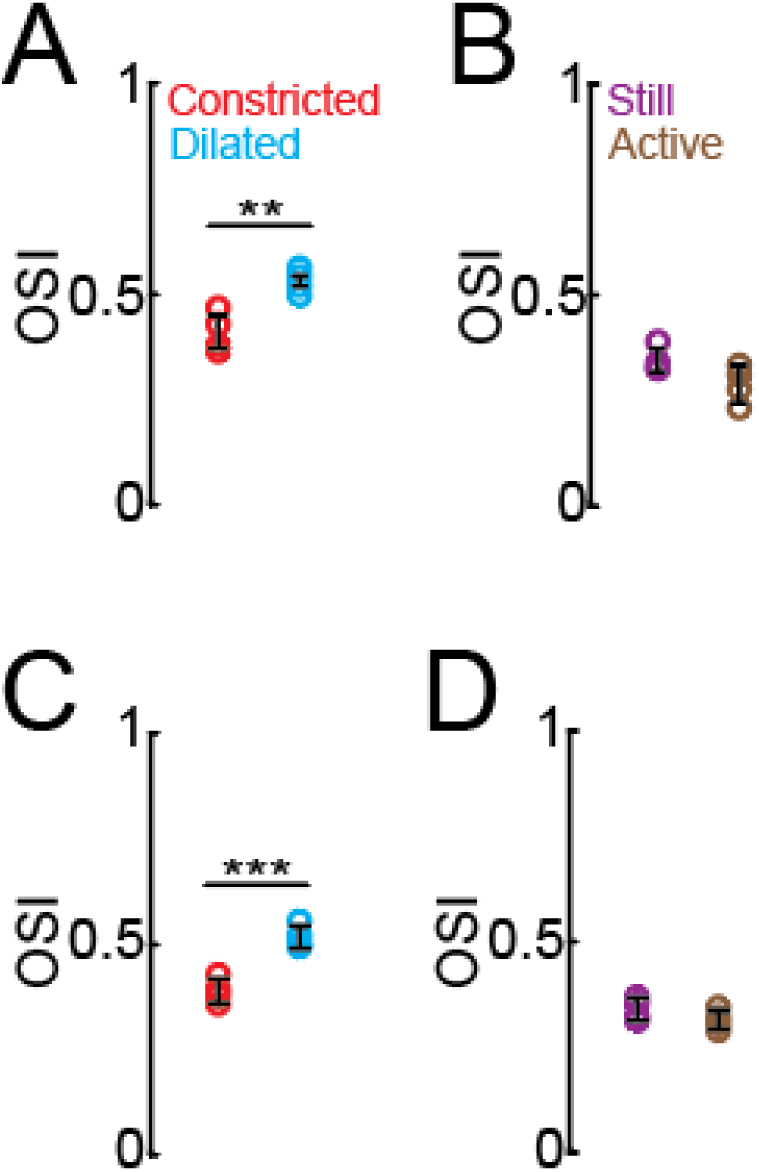
Running and pupil size modulate orientation selectivity. **A.** Trials were first separated based on pupil size (constricted vs dilated) before calculating the orientation selectivity index of V1 neurons (paired *t*-test, t = 5.93, *P* = 0.009). **B.** Trials were split into running or still trials before calculating the orientation selectivity index of V1 neurons (paired *t*-test, t = -2.52, *P* = 0.086). **C.** LVC neurons, constricted vs. dilated OSI (paired *t*-test, t = 24.65, *P* < 0.001). **D.** LVC neurons, running vs. still OSI (paired *t*-test, t = 1.33, *P* = 0.275). \**p*<0.05, \*\**p*<0.01, \*\*\**p*<0.001. N = 4. Mean +/- s.e.m.

## Notes

### Competing Interest Statement

The authors have declared no competing interest.

